# Mesh MEA enables longitudinal electrophysiological recording of cerebral organoids

**DOI:** 10.64898/2026.12.16.774544

**Authors:** Simote T. Foliaki, Gwendolyn Cooper, Curtis Thiele, Vinod Nair, Katie Williams, Sven Schoenecker, Bradley R. Groveman, Hadil El Soufi, Julio Alvarez-Collazo, Benjaman Schwarz, Cathryn L. Haigh

## Abstract

Neuronal network connectivity depends heavily on the 3D architecture of brain tissue models such as cerebral organoids. To preserve this architecture, organoids are often cultured with constant agitation. Assessing the neuroelectrophysiological properties of cerebral organoids has conventionally required short-term stationary recordings on multi-electrode arrays (MEAs) embedded in a planar surface. Such planar MEA studies are limited for longitudinal assessment of brain organoids because they lack technology that preserves the 3D architecture of neural cells. Here, we report that culturing organoids on a mesh MEA enables extended longitudinal recording over several weeks by conserving the neural architecture and synapses of the organoids, while also minimizing metabolic stress and cell death. Longitudinal recording with a mesh MEA will enable investigation of therapeutics with slow kinetics and organoid models of chronic diseases.

## Introduction

Brain organoids are three-dimensional (3D) self-organizing neural cell cultures generated from human pluripotent stem cells, which have become a useful platform for studying neurological diseases. Cerebral organoids (COs) are unguided spheres of neural cells and model the spatiotemporal regionalization of neuronal populations in a growing brain. After 5 months in culture, COs exhibit mature phenotypes, including depletion of SOX2-positive stem cells, presence of astrocytes, and firing of synchronous complex oscillatory activity [1, 2]. Their 3D nature provides tissue architectures composed of highly diverse neuronal populations that generate functional connectivity distinct from traditional monolayered neural cultures[3, 4].

Brain organoids have been used to study neurodevelopment-related neurological disorders, particularly genetic disorders, such as Down syndrome, autism spectrum disorders, and autosomal recessive primary microcephaly [5]. COs have been used to study the early stages of genetic neurodegenerative diseases, such as familial prion diseases, because they lack disease hallmarks, including the accumulation of pathogenic prions [1, 2], yet some exhibit significant changes in energy metabolism and neuronal function [1]. COs can also model infectious diseases, including neurotropic viruses and infectious prion diseases [6, 7]. COs expressing wild-type cellular prion protein faithfully propagate pathogenic prions extracted from post-mortem brain tissue of patients with sporadic Creutzfeldt-Jakob disease, which is associated with metabolic changes and neuronal network dysfunction [8, 9].

A common functional assessment of COs is electrophysiological recordings using microelectrode arrays (MEAs) [2, 10]. Current MEA platforms have proven highly valuable for such measurements but have various limitations that may impact organoid research by compromising long-term viability and structural integrity of neurons [11–14]. For instance, planar MEAs deliver short-term, high-content network recordings. Nevertheless, long-term recordings may be compromised due to flattening of the organoids on the planar surface [13, 15]. In addition, recording from the organoid inner layers requires slicing the organoids [16, 17], which might damage neurons and distort the 3D structure [18]. Similarly, penetrating electrodes provide deep access to the organoid [19–21] but may also cause local tissue damage, making them better suited for endpoint measurements than for continuous evaluation [11]. Alternative, flexible systems address these concerns by encapsulating organoids within conductive scaffolds [22, 23]. Nonetheless, these methods still have limitations, as they either pin the tissue to substrates, rely on complex assembly procedures, or collect data only from the surface of the organoids [15].

To date, most MEA systems require a static culture to ensure good contact with electrodes. While this is appropriate for short-term recording (< 24 hours), static culture for long-term studies can cause adhesion-induced flattening of organoid geometry, creating a nutrient-constricting environment. Mesh MEAs offer an alternative strategy. The organoids are suspended on a scaffold of thin polyimide filaments with 60 embedded titanium nitride electrodes. In this setting, organoids envelop the mesh, wrap around the electrodes, and remain free of solid surfaces, enabling recordings from within the organoids for extended periods while remaining in a static culture [15, 24].

Another factor, the greater neural heterogeneity in COs, also appears to be a key contributor to variability in MEA data on COs. Brain organoids lack a well-defined anatomy, except for the rosettes that often disappear as the organoid matures, making it difficult to define a consistent region or pathway for recording [25]. While COs have somewhat similar proportions of excitatory and inhibitory neurons, the spatial distribution of these neuronal populations can increase variability in studies of neuronal networks [26]. For long-term assessment, recording from a specific region of the organoid or a neuronal population over time would reduce variability, while recording from any part of the organoid over time could increase variability.

Aging in brain organoids is a growing node of research. Reprogramming mitotic cells into induced pluripotent stem cells (iPSCs) resets aging, and thus CO derivatives lack the parent cells’ aging phenotypes [27]. Neuronal firing and oscillatory activity in iPSC-derived organoids are equivalent to those of a neonatal brain [13]. For genetic disorders associated with aging, iPSC-derived organoids provide vital insights into how molecular changes predispose individuals to develop the disease as they age [28]. To study aging in brain organoids, long-term culture with longitudinal assessment of each organoid is necessary, combined with chronic exposure to chemical agents and an environment that induces aging.

In this study, we evaluated whether the mesh MEA is a suitable platform for long-term study of healthy human COs. We collected data on viability and cellular composition by characterizing the electrophysiological activity and structural organization of COs. Our data suggest that the mesh MEA enables non-invasive recordings of the inner layers of COs while preserving organoid structure, cellular composition, and electrical activity.

## Methods

### Organoid Generation

Human iPSCs were obtained from the ATCC (ACS-1023) and Jackson Laboratories (KOLF2.1J). Therefore, according to the NIH Office for Human Research Protections (OHRP), these samples are exempt from Institutional Review Board (IRB) review. Both iPSC lines were derived from healthy donors with no history of neurological disease. As described previously [2, 29], iPSCs were cultured on low-growth-factor Matrigel (Roche), and organoid differentiation was performed using the cerebral organoid differentiation kit (Stem Cell Technologies). After differentiation, organoids were maintained in a standard incubator (5% CO2, 37°C, humidified) on an orbital shaker at 85 rpm in CO maintenance medium (1 × glutamax [ThermoFisher], 1 × penicillin–streptomycin solution [ThermoFisher], 0.5 × non-essential amino acids [Sigma Alrich], 0.5% [v/v] N2 [ThermoFisher], 1% (v/v) B12 with retinoic acid [ThermoFisher], 0.025% (v/v) insulin [Sigma Aldrich], and 0.00035% (v/v) 2-Merceptoethanol [Sigma Aldrich] in 1:1 Neurobasal: DME-F12 medium [ThermoFisher]). The medium was changed twice a week. The COs were cultured for 5 months before being used in this study, at which age neurons are more functionally mature, astrocytes are present, and stem cells are depleted [1].

### Plating organoids and maintenance on MEAs

The MEAs were incubated in 0.1-0.5% PEI (polyethyleneimine) in borate buffer (50 mM boric acid and 23.6 mM sodium tetraborate) for 1 hour at room temperature. The volume of PEI solution required to cover the mesh MEA (Multi Channel Systems; 8×8 TiN electrodes) was ∼300 µL, and the 2D and 3D MEAs on a planar surface (Multi Channel Systems; 8×8 TiN electrodes) required ∼0.5 mL. Residual PEI was washed 3 times with sterile 1× PBS, and the MEAs were air-dried overnight. The MEAs were then coated with ∼100 µL of 10 µg/mL human rLaminin-521 (Corning; in BrainPhys [Stem Cell Technologies] media) at room temperature for 1 hour and washed 3 times with 1× PBS. The COs were then gently placed on the MEA with a minimal level of MEA media, containing a 1:1 ratio of BrainPhys medium to CO maintenance medium. This media level (250 µL for the mesh MEA, 500 µL for the 2D and 3D MEA) was sufficient to cover the organoid with a medium meniscus, pressing the organoid onto the MEA. The organoid was incubated in a CO_2_ incubator for 1 hour without shaking before additional MEA media was added to fully submerge the organoid. For the mesh MEA, ∼100 µL was added gently to the top chamber, and for the other MEAs, ∼200 µL was added slowly to the wall of the chip. The organoids were then incubated overnight without shaking, after which the MEA media were topped up to a total of 1 mL. The medium was changed twice a week and circulated daily by gently pipetting 500 µL through the two holes in the mesh wall or to the wall of the 2D and 3D MEAs. This allowed nutrient circulation in static culture.

### MEA recording and analysis

We recorded spontaneous extracellular voltage signals weekly, starting at 2 days post-plating, on the Multi Channel System MEA2100 using McRack acquisition software. Each recording was 2 minutes at a sampling frequency of 25 kHz. The signals were filtered with low-pass and high-pass 2^nd^ order Butterworth filters between 300 and 3500 Hz. Neuronal population spikes were detected using a threshold detection protocol in which any signal stronger than 4.0 standard deviations of the noise was a spike. A neuronal burst was determined as at least 4 spikes within 0.1 seconds. A network event consisted of overlapping neuronal bursts detected by at least 2 electrodes. The neuronal network connectivity graph was generated by MEAnalyzer [30]. For electrical stimulation, we used the LTP Director software to apply increasing stimulus strength to an electrode with substantial neuronal firing, with neighboring electrodes showing similar activity. The stimuli were 100, 311, 522, 733, 944, 1155, 1366, 1577, 1788, and 2000 mV applied sequentially in 10-second intervals. Following the stimulation, spontaneous extracellular voltage signals were recorded after 10 minutes and 2 hours. For pharmacological inhibition of neuronal activity, a cocktail containing 30 µM NBQX and 100 µM AP5 (prepared in BrainPhys media) was added to the COs on the mesh MEA for 5 minutes before recording.

### Lactate dehydrogenase (LDH) analysis

Extracellular LDH was measured using the cytotoxicity detection kit plus [LDH] (Roche). Briefly, a 45:1 mixture of dye to catalyst solution was prepared, and 50 μL of it was added to 50 μL of culture medium, which had been conditioned for at least 18 hours, and incubated for 15 min at 37°C. The reaction was quenched with 5 μL of the stop solution, and absorbance was immediately measured at 492 nm using ausing a ClarioSTAR plate reader (BMG).

### Presto blue (cell metabolism)

Cell metabolism was measured using PrestoBlue Cell Viability Reagent (Invitrogen Cat. A13262). COs were incubated in PrestoBlue solution (1:10 dilution in MEA media) for 15 minutes in a CO_2_ incubator. The fluorescence of the PrestoBlue solution was measured at 590 nm in ClarioStar plate reader (BMG).

### LCMS – Metabolomics

#### Metabolite Sample Extraction

For all liquid chromatography tandem mass spectrometry (LCMS/MS) methods, LCMS grade solvents were used. All organoids (5 per group) were directly immersed in 0.4 mL of ice-cold methanol. To each sample, 0.4 mL of water and 0.4 mL of chloroform were added. Samples were shaken for 30 minutes under refrigeration and centrifuged at 16k ×g for 20 minutes. 400 µL of the top (aqueous) layer was collected and diluted as necessary in 50 % methanol in water for metabolomic analysis.

#### Metabolomics

Aqueous metabolites were analyzed using a LD40 XR UHPLC (Shimadzu Co.) system for separation and a 6500+ QTrap mass spectrometer (AB Sciex Pte. Ltd.) for detection. Metabolites were separated across a Phenomenex Kinetex F5 column (100 Å, 2.6 µm, 100 × 2.1 mm) and eluted with a gradient from 100% 5 mM ammonium acetate, 5% acetonitrile in water apparent pH 7.5 to 100% 8 mM ammonium acetate, 5% water in acetonitrile apparent pH 7.5 over 7 minutes. Metabolites were measured with polarity switching using previously calibrated multiple reaction monitoring (MRM) ion pairs.

#### Metabolomic analysis

All signals were visually inspected for presence and integrated using SciexOS 3.1 (AB Sciex Pte. Ltd.). Metabolites with multiple MRMs were quantified with the higher signal to noise MRM. Signals with greater than 50% missing values across the set were discarded and remaining missing values were replaced with 20% of the lowest registered signal value. Where appropriate, signals with a QC coefficient of variance greater than 30 % were discarded. Filtered datasets were total sum normalized after initial filtering. A Benjamini-Hochberg method for correction for multiple comparisons was imposed for both metabolomics datasets.

### Scanning electron microscopy

The CO was fixed in 2% paraformaldehyde and 2.5% glutaraldehyde in 0.1 M sodium cacodylate and stored at 4°C overnight. The next day, the mesh MEA containing the organoid was cut out from the plastic MEA casing with a No. 11 scalpel blade and transferred to a well plate. The organoid was rinsed in 0.1 M sodium cacodylate buffer and post-fixed in 1% osmium tetroxide, then reduced with 0.8% potassium ferrocyanide in 0.1 M sodium cacodylate buffer. After rinsing with water, the organoid was dehydrated through a graduated ethanol series. After three exchanges with 100% ethanol, the sample was critical point dried using a Bal-Tec CPD 030 (Leica Microsystems, Buffalo Grove, IL) and mounted on an angled SEM stub with a carbon conductive tab (Ted Pella, Inc., Redding, CA). The organoid was coated with 6 nm of iridium on an ACE600 sputter coater (Leica Microsystems, Wetzlar, Germany) and imaged using a Hitachi SU8000 scanning electron microscope (Hitachi High-Tech America, Schaumburg, IL) operating at 5.0 kV.

### Fluorescence staining and analyses

COs were removed from the MEAs and fixed in 10% formalin for 24 hours at 4°C. For whole-organoid staining, the fixative was quenched with 300 mM glycine for 10 minutes. Organoids were permeabilized by incubating in 1× PBS-T (0.1% Tween-20) for 45 minutes, blocked in blocking solution (0.2% w/v BSA, 0.1% Triton X-100) for 1 hour, and incubated for 24 hours with primary antibodies PSD95 (ab18258; 1:1000 dilution), Synaptophysin [ab8049; 1:1000 dilution], and MAP2 (ab5392; 1:2000). The COs were then washed 3 times (15 minutes/wash) in the blocking solution, incubated with appropriate Alexa Fluor secondary antibodies or phalloidin at 1:1000 dilution, and washed 3 times (15 minutes/wash), with the first wash containing DAPI (1:10K). All labeling and washes were conducted at 4°C while shaking. The COs were then incubated in the clearing solution (60% glycerol, 2.5 M fructose, 7.3 mM Tris, 1.24 mM EDTA, 2.5 M urea) for 1 hour at room temperature. Images were acquired on a confocal microscope (Zeiss laser-scanning LSM 880 driven by ZEN v.2.3 software) using a 25× glycerol objective.

For cryostat sections, formalin-fixed COs were incubated in 30% (w/v) sucrose for 24 hours at 4°C, embedded in OCT (painted with blue ink to locate them when sectioning) at 20°C, and sectioned into 10 µm-thick slices for synaptic analyses and 30µm for cytoskeletal analyses. Slices were blocked with blocking solution (5% w/v BSA, 0.3mM Glycine, 0.1% Triton x-100 in 1× PBS) for 1 hour at room temperature, incubated in primary antibodies (PSD95 [ab18258; 1:200 dilution]; MAP2 [ab5392; 1:500 dilution]; Synaptophysin [ab8049; 1:200 dilution]; CPT1a [ab128568.; 1:100 dilution]; TOMM20 [ab186735; 1:200 dilution]) overnight at 4°C. The slices were washed 3 times in 1×PBS and incubated in appropriate secondary antibodies or Phalloidin (1:500 dilution) for 1 hour at room temperature.

Sections were then washed 3 times, with the first wash containing DAPI (1:10k dilution) and mounted with SlowFade Diamond Mountant medium (Invitrogen). Images were taken by a Nikon confocal microscope (Nikon ECLIPSE Ti2). For cytoskeletal morphology analyses, we deconvolved the phalloidin images in Huygens Professional 26.04 and exported them as TIFF files for skeletonization and extraction of cytoskeletal length, triple-point branches, and branch length using ImageJ 1.54p.

For live imaging, live COs were labeled with 300 nM MitoTracker and 1 µM MitoSox in phenol-free BrainPhys media (Thermo Fisher). For the Cyto3D Live-Dead assay, the dye was diluted 1:50 in phenol-free BrainPhys media and incubated with the COs for 15 minutes before imaging. Nuclei were labeled with NucBlue (∼2 drops per 1 mL) immediately before imaging. Images were acquired on a Nikon confocal microscope with a 40× air objective in a standard CO_2_ incubator. The mitochondrial surface volume was measured in Huygens Professional 26.04 using the Object Analyzer tool. Colocalization between MitoTracker and MitoSox was measured in Huygens using its Coloc Analyzer tool.

### Western blotting

COs were lysed at 10% (w/v) in 1× RIPA buffer (Thermo Fisher) containing 1× protease inhibitor (Sigma). Lysates were denatured by boiling for 5 minutes in 1× sample buffer containing 2.5% beta-mercaptoethanol, and 20 µL (containing 15 µL lysate) of each sample was resolved on a 4-12% Bis-Tris gel by SDS-PAGE (Thermo Fisher). Proteins were transferred onto a PVDF membrane, which was blocked in blocking solution (Thermo Fisher) for 30 min and incubated overnight at 4°C with shaking in primary antibodies S100β (ab52642 at 1:2000 dilution) and GFAP (ab7260 at 1:10K). The membrane was washed 3 times with 1× TBS-T (containing 0.1% Tween-20), incubated with the appropriate HRP-conjugated secondary antibody (1:5k dilution) for 1 hour at room temperature, and washed 3 times with 1× PBS-T. The protein band of interest was then developed in Super Signal West Atto Ultimate Sensitivity enhanced chemiluminescent substrate for 2-5 minutes, imaged with an iBright imaging system (Invitrogen), quantified with ImageJ, and normalized to total protein determined by Coomassie staining.

### Statistics and data analysis

Statistical analyses were performed in Prism (version 10.4.1). The statistical test used is listed in the figure legends. Details of image and electrophysiological analyses are described in the Methods section, following the data acquisition methodology.

## Results

### Plating organoids on MEA chips

MEA technology from Multi Channel Systems incorporates 2D and 3D electrodes on a flat surface and, more recently, 2D electrodes on a suspended mesh for recordings in COs (Figure 1 A). Our goal was to compare CO activity and health when cultured long-term on mesh versus flat-surface MEAs. We plated organoids on each type of electrode using the same protocol. The MEAs were coated with PEI and laminin to enhance organoid adherence. For each MEA chip, a CO was gently placed onto the MEA in a small volume of medium, sufficient to form a concave meniscus that covered and gently pressed the organoid against the MEA. The chip was incubated without agitation for 1 hour to promote attachment. After this time, medium was topped up to fully submerge the organoid without filling the entire chamber, and the culture was incubated overnight. This step was crucial for restoring the organoid’s shape, using just enough medium to prevent floating and detachment. The chamber was then gradually filled with the remaining long-term culture medium (Figure 1 B). After 24 hours, an LDH cytotoxicity test showed no difference between organoids on MEAs and those in floating culture controls (see Figure 1C), indicating that attachment to MEAs was not cytotoxic. After 4 weeks, the mesh and electrodes appeared to have penetrated the organoids up to ∼75 µm (Figure 1 D), with the neurons wrapping around the electrodes (Figure 1 E). Overall, organoids were plated on laminin-coated MEAs, with a gradual increase in medium volume to ensure proper adherence. The neurons subsequently interacted and enveloped the electrodes in the CO.

**Figure 1:**
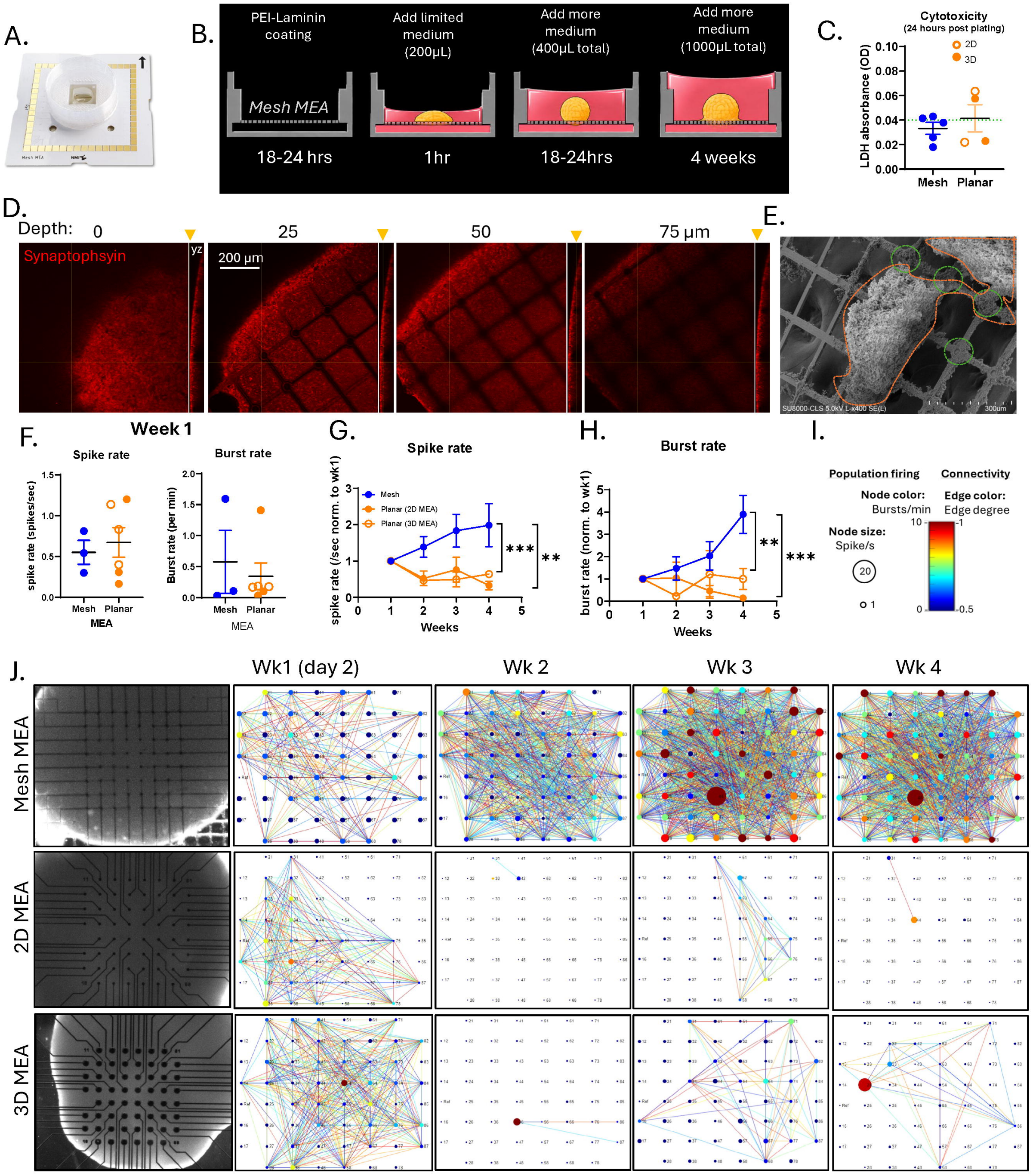
Plating and recording the spontaneous neuronal activity of Cos. **A**. The mesh MEA chip. **B**. Schematic displaying how the COs were plated on the mesh MEA. See Methods for a detailed description. **C**. LDH cytotoxicity test 24 hours after plating the COs on the mesh MEA and planar MEAs (open circles were COs on 2D MEA and filled circles were COs on 3D MEA). The green dotted line indicates the average for those COs in the floating-culture control. **D.** Immunofluorescence images of an organoid on a mesh MEA labeled with synaptophysin, captured sequentially from its base where it adheres to the mesh, at depths of 0, 25, 50, and 75 micrometers into the organoid. The right panel in each image shows the XZ view, and the hairpin (or the yellow arrowhead) indicates the plane of each image. **E.** Scanning electron microscopy image of areas where the CO (outlined with a dotted orange line) adhered to the mesh and electrodes (outlined with green dotted circles). **F-G.** Spike rate and burst rate at week 1 comparing mesh and planar MEAs in orange (open circles: 3D MEA and closed circles: 2D MEA). **G-H**. Spike and burst rates longitudinally recorded for 4 weeks, and normalized to week 1, for COs cultured on mesh MEAs (n=3) and on 2D (n=3) and 3D (n=3) MEAs on a planar surface. Asterisks on the right represent statistical comparisons between MEAs (2-way ANOVA with Šídák’s multiple comparisons; 95% CI). **I-J.** Representative network connectivity graphs for COs cultured on mesh MEA (top), and planar 2D and 3D MEAs (bottom two), at weeks 1-4. The left panel displays images of COs on the electrodes. Each node of the graph is an electrode (60 electrodes total), and as the Keys in I show, node size represents the spike rate, node color indicates the burst rate, and edge color shows the degree of connectivity or overlap of bursts between electrodes. C, F-H. Data are presented as mean ± SEM. Each dot represents a CO. *p<0.05, **p<0.01, ***p<0.001.

### Mesh MEA enables long-term recording of neuronal network activity

One limitation of current MEA technology is the lack of vessels that keep organoids viable for long-term recording while remaining stationary to ensure a robust neuron-electrode connection. To assess how well the mesh MEA sustains healthy neuronal activity in COs over the long term, we recorded neuronal firing, bursts, and connectivity for 4 weeks. In parallel experiments, we monitored the activity of COs plated on planar-surface MEAs, including 2D and 3D electrodes, to determine whether static culture on a flat surface is detrimental to COs, as has been reported previously [3, 15]. At week 1, the spike rate and burst rate were not different between MEAs (Figure 1F), hence we normalized all time points per group to week 1. However, starting at week 2, the planar MEAs showed significantly lower neuronal firing rate (Figure 1G), burst rate (Figure 1H), and connectivity (Figure 1J) than mesh MEAs. Thus, while all MEAs performed similarly in short-term culture, mesh MEAs showed better long-term performance.

### Mesh MEA allows stimulation and Inhibition of neuronal firing

To confirm that the long-term activity recorded on mesh MEA was generated by populations of healthy neurons with intact plasticity, we stimulated COs on mesh MEA at 4 weeks with increasing stimulus strengths and recorded their spontaneous synchronous activity at 10 minutes and 2 hours post-stimulation to measure short-term and long-term alterations in synaptic activity. Interestingly, the burst rate (Figure 2 B), which was abolished by NBQX and AP5 (Figure 2C), and network connectivity (Figure 2D, E) were unaltered after 10 minutes but significantly increased after 2 hours. However, peak amplitude increased significantly at 10 minutes but remained unchanged at 2 hours (Figure 2F, G). These findings demonstrate that neuronal populations interacting with the mesh MEA function normally and can generate stronger neuronal firing in response to electrical stimuli, which evolves into frequent firing as they recover from the stimulation.

**Figure 2:**
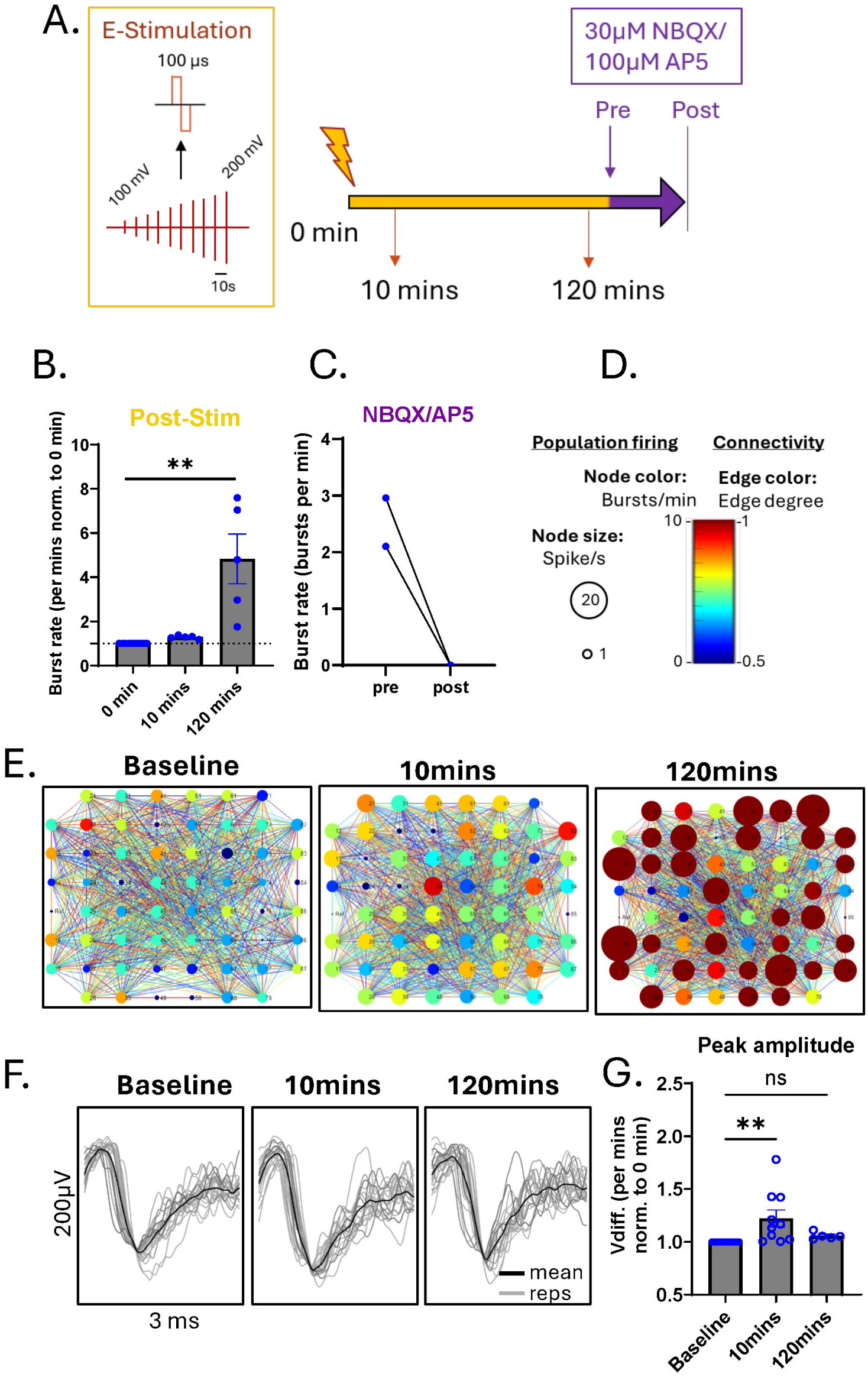
Stimulation and inhibition of neuronal spiking in COs cultured on mesh MEA. **A**. Schematic diagram showing how COs cultured on a mesh MEA for 4 weeks were stimulated with 10 electrical pulses, each lasting 100 µs, at amplitudes increasing from 100 to 2000 µV and delivered 10 s apart (left panel). Spontaneous extracellular voltage signals were then recorded 10 and 120 minutes after AMPA and NMDA receptors were inhibited with antagonists (right panel). **B.** Comparison of the burst rate between pre- and post-stimulation by the Kruskal-Wallis test (95% CI) with Dunn’s multiple comparisons. **C**. The burst rate before and after exposure to NBQX and AP5. **D-E**. Representative network connectivity graphs in COs cultured on mesh MEA before (baseline) and after 10 and 120 minutes of the electric stimulation, displaying 60 nodes (each is an electrode), spike rate (node size), burst rate (node color), and degree of connectivity or overlapping bursts between electrodes (edge degree). Keys are in D. **F-G**. The peak amplitudes before and after 10 and 120 minutes of the electric stimulation, displaying representative traces of spikes in grey with the average in black (F) and the quantification of the amplitudes compared between time points by one-way ANOVA (95% CI) with Dunn’s correction for multiple comparisons (G). B, G. Data are presented as mean ± SEM. Each dot represents a CO. **p<0.01

### Mesh MEA prevents synaptic loss associated with long-term static culture

To evaluate how mesh MEA supports long-term neuronal firing and network communication, we studied synapses after week 4. This involved immunofluorescence imaging, in which we labeled dendritic spines with MAP2, postsynaptic sites with PSD95, and presynaptic sites with synaptophysin. To visualize synapse network distribution and density within the outer 100µm layer, we immunolabeled and confocal-imaged 3D COs after clearing with a fructose-glycerol solution. Synaptophysin and MAP2 levels appeared higher in COs on mesh MEA, forming a more complex network than on planar MEA (Figure 3A, B). To quantify synaptic markers, we stained synapses in cryostat sections because this method provides more precise staining for analysis, as synapses in deeper layers are less accessible for staining and imaging in 3D COs (Figure 3C, D). The mesh MEA exhibited significantly higher levels of MAP2 (Figure 3E) and PSD95 (Figure 3F), while synaptophysin remained unchanged (Figure 3G). The colocalization of MAP2 and PSD95, which estimates postsynaptic density-containing dendritic spines, was significantly higher in mesh than in planar MEA (Figure 3H). This confirms CO synaptic loss occurs in long-term static culture and that the mesh MEA better preserves CO synapses compared with the planar culture.

**Figure 3:**
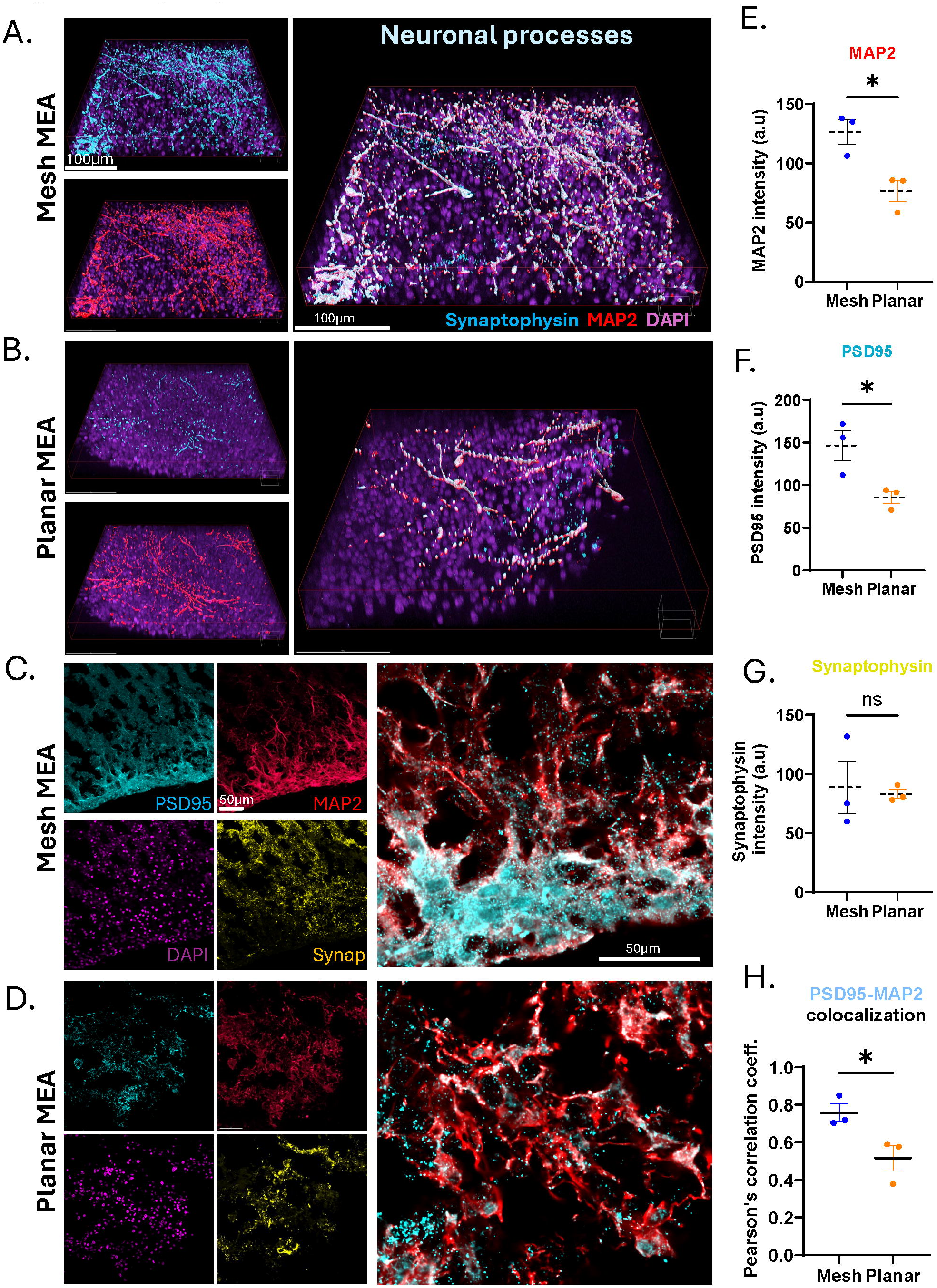
Synaptic loss associated with long-term static culture. **A-B**. Immunofluorescence (IF) images of synapses labeled with synaptophysin and MAP2 in whole COs following clearing with glycerol-fructose solution (see Methods) after culturing for 4 weeks on mesh MEA (A) or planar 2D MEA (B). **C-D**. Representative IF images of synapses labeled with PSD95, MAP2, and Synaptophysin in cryostat sections from COs cultured on mesh (C) and planar (D) MEAs. **E-G**. Scatter plots of the quantification of synaptic markers in C and D, comparing the mean intensity between MEAs by Welch’s t-test (95% CI). Each dot represents a CO. **H.** The colocalization by Pearson’s correlation of PSD95 and MAP2 was compared between groups by Welch’s t-test (95% CI). Each dot represents an organoid. Data are presented as mean ± SEM. *p<0.05.

### Neural network architecture is better preserved for the mesh MEA than the planar

Floating and agitating culture have been shown to be essential for maintaining neural network structure and viability [3]. To assess the effect of mesh MEA on the neural architecture of COs in long-term static culture, we labeled neurons with Phalloidin to visualize neuronal processes in 3D COs and cleared them to image intact neuronal architecture within 100 μm of the surface. Phalloidin revealed a clear, complex cellular network in COs from the floating culture control and mesh MEA, but not in COs cultured on planar MEA (Figure 4A). To assess neuronal network architecture beyond 100 μm in depth, we prepared CO sections and labeled them with MAP2 and Phalloidin (Figure 4 B). We observed not only a loss of cytoskeletal MAP2 and Phalloidin in COs on planar MEA (Figure 4 B), but also shorter cytoskeletal structures (Figure 4C) and fewer, shorter branches (Figure 4D, E). Long-term static culture results in cytoskeletal damage and loss of neural architecture, likely due to CO flattening, which is significantly lessened by culture on the mesh MEAs compared with the planar MEA electrodes.

**Figure 4:**
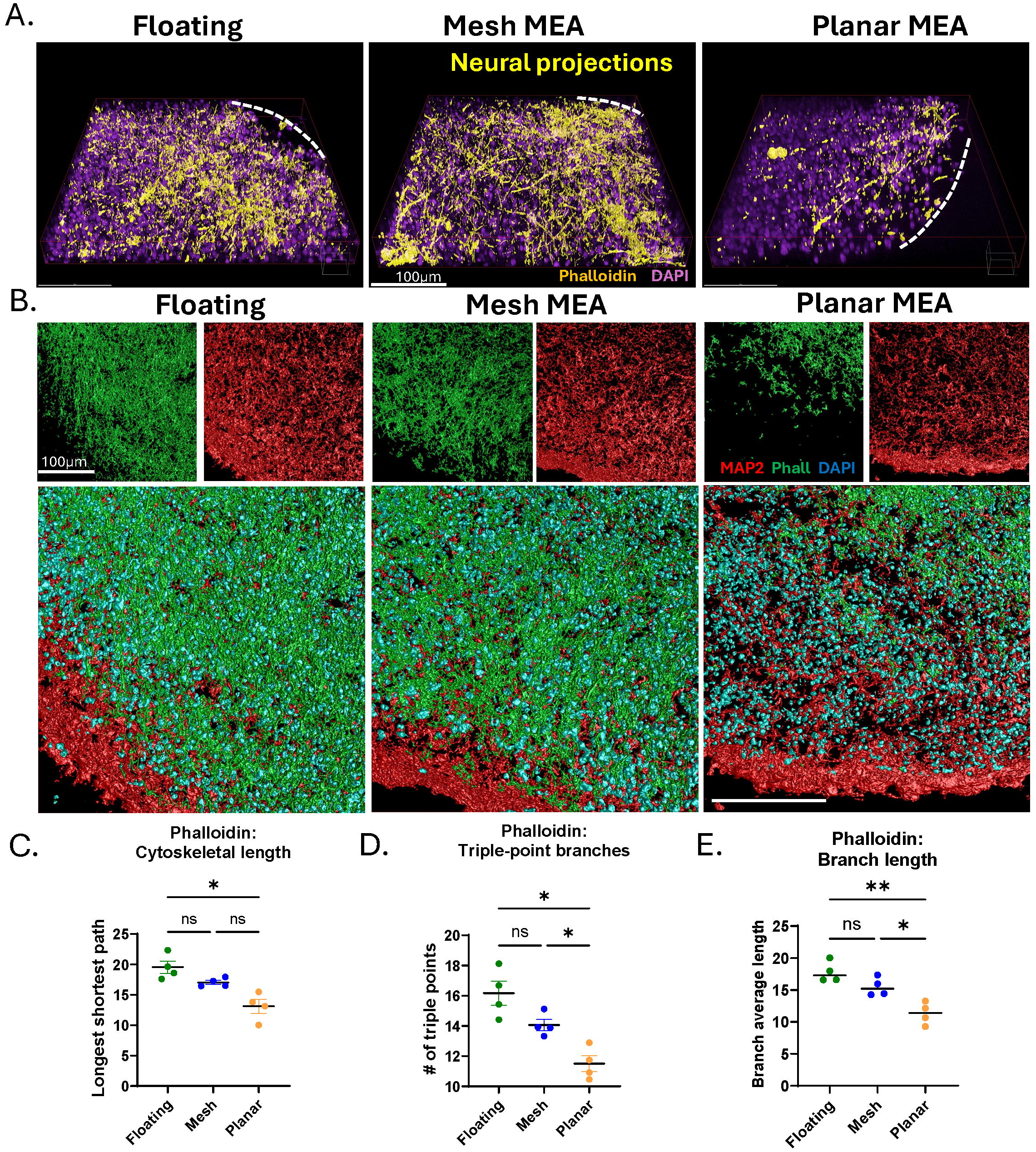
Neuronal network architecture in long-term planar, mesh and floating culture. **A**. Fluorescence images of whole COs labeled with Phalloidin and DAPI after culturing for 4 weeks in normal floating culture, on mesh MEA, or on planar MEA to assess the neural processes. The dotted line marks the edge of the CO. **B**. Fluorescence images of cryostat sections of COs labeled with MAP2 and phalloidin after 4 weeks in floating culture, on mesh or planar MEA, to assess cytoskeletal structures. **C-E**. Analyses of Phalloidin to assess cytoskeletal length (C), structures with multiple branches (D), and branch length (E). Brown-Forsythe and Welch ANOVA tests (95% CI) were used for statistical comparisons. Each dot is an organoid. Data are presented as mean ± SEM. *p<0.05, **p<0.01.

### Planar MEA culture causes metabolic stress

To evaluate cell metabolism in long-term cultured COs on MEAs, we used Prestoblue, a resazurin-based assay that measures viability and metabolic activity. After 2 and 4 weeks, COs on mesh MEAs showed Prestoblue results similar to those of floating controls. Conversely, COs on planar MEAs had significantly lower Prestoblue values, indicating less metabolic potential, typically associated with lower cell viability (Figure 5A). To further resolve these differences, we examined the metabolic landscape of the organoids under each growth condition using a broad targeted metabolomics strategy. The dominant source of variance in metabolomics results was between floating controls and both mesh and planar MEAs, which may be due to the effects of immobilization (Figure 5B). When compared directly, mesh and planar MEAs did show differences in glycolytic, amino acid, nucleotide salvage, and neurotransmitter pathways (Figure 5C). Notably planar MEAs showed increased levels of dopamine and metabolites of histamine (1-methylimidazole-4-acetic acid) compared to both mesh MEAs and floating controls suggesting that select neurotransmitter levels were influenced by the growth matrix (Figure 5D). These data suggest that there are functional neurometabolic differences associated with the choice of growth scaffold.

**Figure 5:**
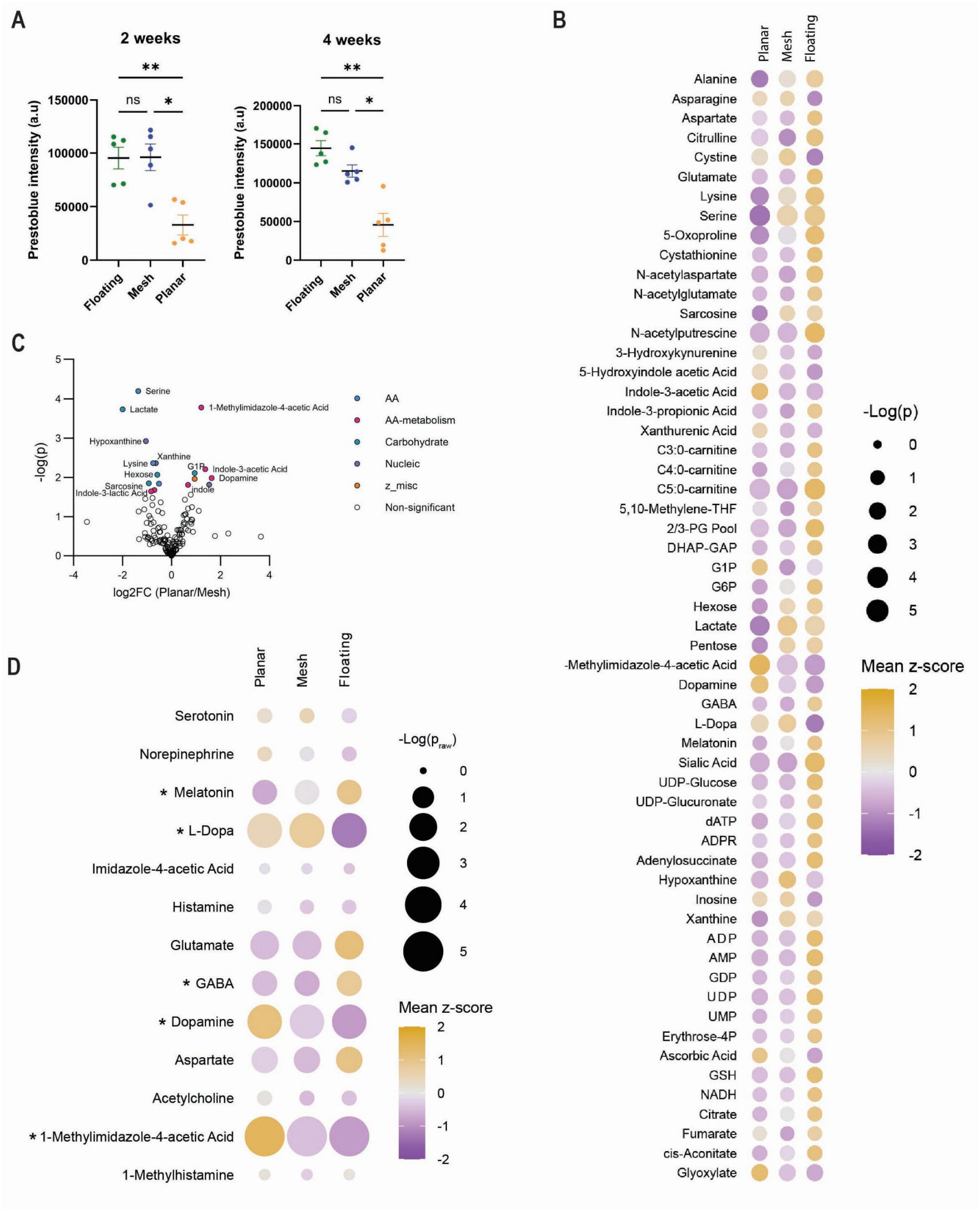
Long-term planar culture causes metabolic stress. **A**. PrestoBlue assessments of cell metabolism in COs after 2 weeks (left plot) and 4 weeks (right plot) of culture on floating culture, mesh MEA, and planar MEA. Statistical analysis was performed using Brown-Forsythe and Welch ANOVA tests (95% CI) with Dunnett’s correction for multiple comparisons. Data are presented as mean ± SEM. Each dot represents a CO. *p<0.05, **p<0.01. **B**. A bubble plot comparing metabolites in COs cultured for 4 weeks on mesh MEA, planar MEA, and in normal floating culture (n=5 per group). Statistical comparisons were performed using one-way ANOVA (95% CI) with a 10% false discovery rate (FDR). Bubble size indicates the degree of statistical significance, and color indicates the z-score difference. **C**. A volcano plot showing metabolite fold changes comparing planar and mesh MEA. Statistical analysis was performed using a multiple Student’s t-test (95% CI) with a 20% FDR. The key indicates categories that reached statistical significance. **D.** A bubble plot comparing key neurotransmitters across three groups. Statistical analysis was performed as described in B.

### Mitochondrial damage is observed in long-term planar but not mesh MEA culture

To evaluate mitochondrial health in COs cultured for 4 weeks on mesh and planar MEA relative to floating culture, we assessed mitochondrial potential using mitoTracker labeling and measured mitochondrial ROS levels with mitoSOX to determine mitochondrial superoxide production. COs on the mesh MEA and the floating culture showed no difference in mitoTracker-labeled mitochondrial mass or network; however, COs on the planar MEA showed significantly lower mitochondrial volume, indicating a severe loss of mitochondria or loss of mitochondrial membrane potential (Figure 6A, B). A lower mitoTracker-mitoSOX colocalization was measured in COs on planar MEA than in those on mesh MEA and in floating culture (Figure 6 A, C), which is a further sign that mitochondria are damaged or depolarized. To confirm mitochondrial loss and damage, we immunolabeled mitochondria with TOMM20 and confirmed that COs on planar MEA, but not those on mesh and in floating culture, showed fragmented mitochondria that colocalized significantly less with CPT1a, the enzyme on the mitochondrial outer membrane that attaches carnitine to fatty acids for beta oxidation (Figure 6 D, E). Thus, COs on planar MEA harbored fragmented mitochondria that were unable to perform beta oxidation. Extended static culture on a planar MEA causes mitochondrial damage and reduces mitochondrial function.

**Figure 6:**
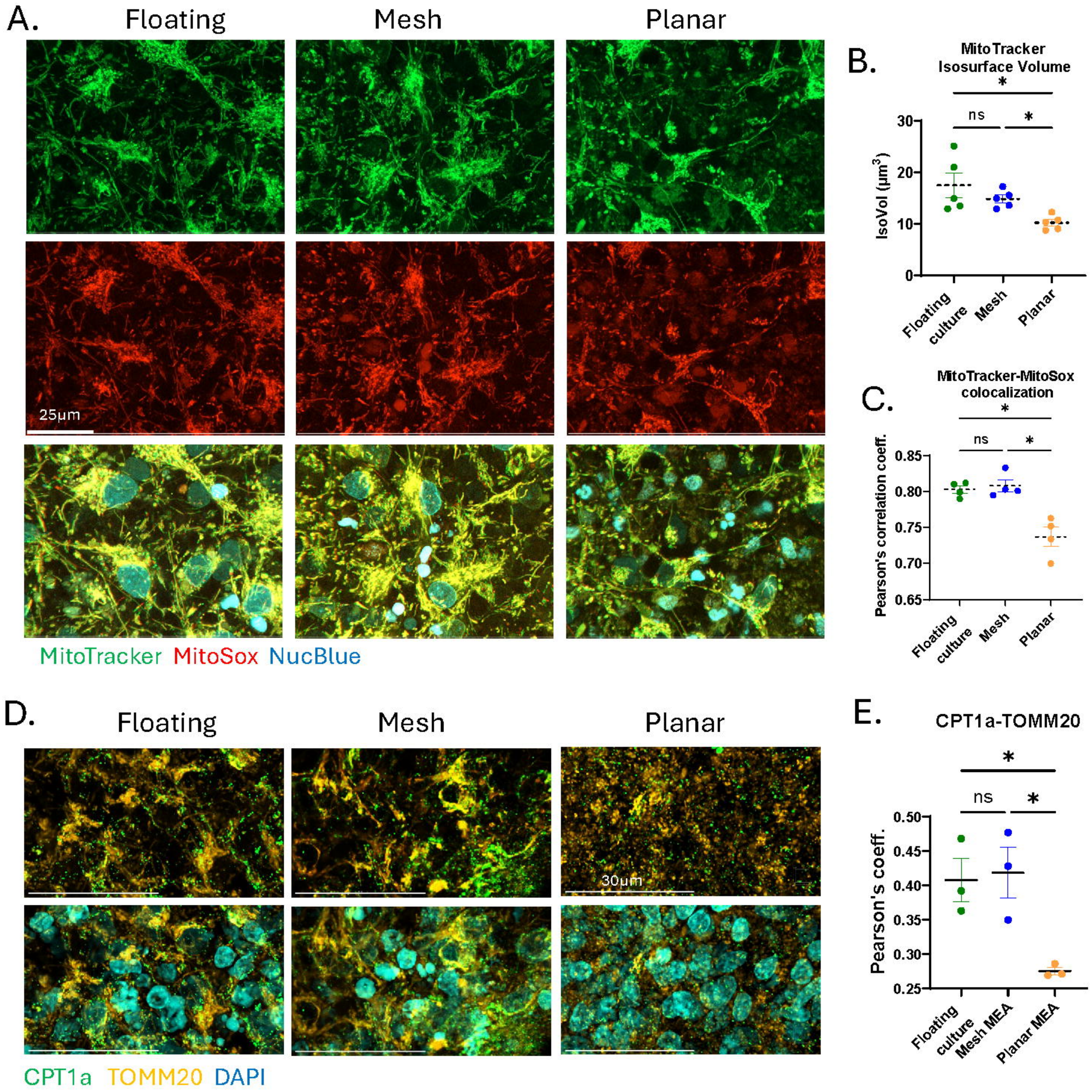
Mitochondrial damage in long-term cultures. **A**. Fluorescence images of MitoTracker, MitoSox, and Nucblue in live COs cultured in floating culture, on mesh MEA, and on planar MEA for 4 weeks. **B-C**. Plots of mitochondrial volume measured based on MitoTracker (B) and MitoTracker-MitoSox colocalization (C). The mean readouts were compared between groups by Kruskal-Wallis test (95% CI) with Dunn’s correction for multiple comparisons. **D**. Immunofluorescence images of COs labeled with CPT1alpha, TOMM20, and DAPI after 4 weeks of culturing in floating culture and on mesh MEA and planar MEA. **E**. Plot comparing colocalization between CPT1alpha and TOMM20, along with the mean Pearson correlation coefficient, was analyzed by 1-way ANOVA (95% CI) with Tukey’s correction for multiple comparisons. Each dot represents an organoid. Data are presented as mean ± SEM. *p<0.05.

### Long-term planar MEA culture produces more cell death

Given the mitochondrial damage, metabolic stress, cytoskeletal collapse, synaptic loss, and impaired neuronal network activity observed in COs cultured long-term on a planar MEA, we examined cell death. The LDH cytotoxicity assay at 2-4 weeks revealed significantly higher LDH secretion in COs on planar MEA than in those on mesh MEA and in floating cultures (Figure 7A), indicating cell membrane leakage and cell death. Live-dead labeling confirmed this at 4 weeks: COs on mesh MEA showed more green membrane staining for live cells, while COs on planar MEA showed more red nuclei for dead cells (Figure 7B-D). The decline in neuronal markers indicated that neurons are impacted by cell breakdown (Figure 3), but we also questioned whether support cells were affected. We measured astrocyte levels using S100β for total astrocytes and GFAP for reactive astrocytes at 4 weeks and found them significantly lower in COs on planar MEA (Figure 7E-G), revealing that stress from long-term static culture also affected support cells. Overall, long-term culture on planar MEA results in more cell death than floating cultures and mesh MEA cultures.

**Figure 7:**
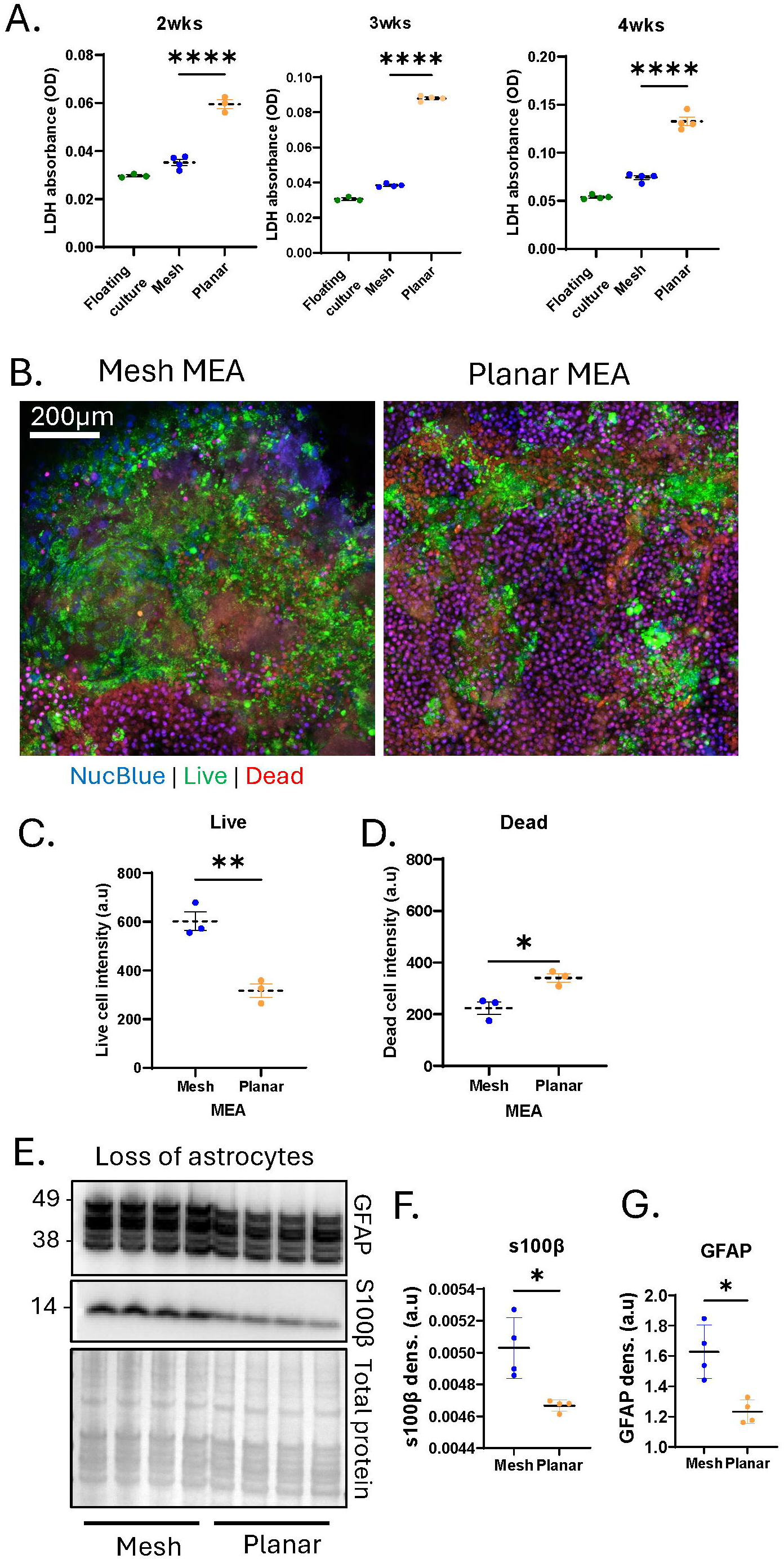
Cell death and astrocyte loss in planar culture. **A.** Plots of LDH cytotoxicity assays measured after 2, 3, and 4 weeks of culturing COs in floating culture or on mesh and planar MEAs. The mean LDH was compared between groups by 2-way ANOVA (95% CI) with Dunnett’s correction for multiple comparisons. Each dot is a CO. **B.** Representative images of live COs after 4 weeks on mesh and planar MEAs, labeled with Cyto3D Live-Dead stain 3D Live, showing live and dead cells as well as NucBlue. **C-D.** Quantification of images shown in B, displaying the intensity of live cells (C) and dead cells (D). The mean intensity was compared between the two groups by Welch’s t test (95% CI). Dots are fields of view from 3 COs. **E.** Western blot for astrocyte markers S100 beta and GFAP in lysates from COs cultured for 4 weeks on mesh and planar MEAs, with total protein stained by Coomassie. **F-G.** Quantification of S100 beta (F) and GFAP (G) in E. Mean densitometric values were compared between groups using the Welch’s t test (95% CI). Each dot represents an organoid. Data are presented as mean ± SEM. *p<0.05, **p<0.01, ***p<0.001, ****p<0.0001.

## Discussion

The increasing interest in brain organoid research has propelled the advancement of various MEA technologies aimed at enhancing recording sensitivity and customizing solutions to address specific research questions. Long-term MEA recording for longitudinal studies has been challenging because static culture on flat surfaces induces stress [31].

Herein, we aimed to determine if attaching COs to a suspended mesh of electrodes for long-term repeated measurements of neuronal function could better preserve the organoid structure, health and function. Our results confirmed that long-term static and adhered planar culture caused significant stress responses in the COs with loss of synaptic function. Organoids cultured long-term without shaking on mesh MEA exhibited more robust neuronal firing and network activity than those on planar-surface MEA. Neuronal activity detected by the mesh MEA responded to electrical stimulation and pharmacological inhibition of ionotropic receptors, and synapses and neuronal architecture were preserved for the duration of culture.

There are several explanations for why static culture on a flat surface stresses organoid cells more than on a mesh. The flat surface restricts nutrient and oxygen circulation to the base of the organoid, causing hypoxia and metabolic stress [32]. Organoids cultured on a planar surface begin to flatten distorting neuronal architecture, and cells start to migrate away from the organoid core further changing the organoid structure. These migrating neurons also form interconnected networks that might function independently of the organoid [33]. It is known that parallel cultured 2D and 3D cells exhibit different qualities, for example telencephalic monolayers show an increased proliferative phenotype when compared with their paired organoids [34] and this was associated with increased integrin signaling and changed cellular transcriptome. Three-dimensional cultures are also thought to better reflect tissue responses to drug treatments [35]. Thus, for long term experiments, approaches that can better maintain the 3D integrity of the organoid may produce more biologically relevant data.

For measurements of neuronal function, the mesh MEA offers one approach to this problem. It allowed neurons to intertwine tightly with the MEA and our analysis showed that the mesh MEA can be incorporated up to 75 µm inside the COs after 4 weeks. This resulted in a more robust detection of activity. A limitation of our current study was that we did not culture the organoids on the mesh MEA beyond 4 weeks, choosing to compare the mesh MEA with the planar MEA cultures while the latter were still viable. Future studies to monitor organoid activity over longer time periods will address the question of how long the mesh MEA can reliably detect activity. As the organoid integrates the mesh and it penetrates deeper over time, assessment of activity in deeper regions may be possible.

This, however, may also be a limitation of the organoid model as the core of most organoids is susceptible to becoming necrotic due to the lack of nutrient and oxygen diffusion. It remains to be determined whether the mesh could integrate to a depth where activity is deemed too weak for further analysis but our results showed detection was reliable to at least four weeks.

In this study, we have demonstrated that long-term CO culture on mesh MEAs preserves electrical stability, synaptic structure, and organoid health better than on planar MEAs. Our conclusions support that planar and mesh MEAs best serve different purposes and that it would be beneficial to choose the best MEA platform for the study design. For short term readings the planar MEAs performed equivalently to the mesh, likely because architecture is maintained over the shorter period of time. Short-term studies have effectively used the planar MEA for up to 24 hours in static culture [9, 36]. Thus, mesh MEA culture offered no specific advantage for experiments requiring a single or short-term measurement. However, for longer term experiments, requiring days to weeks, the mesh MEA produced more robust data that was associated with better preservation of the CO architecture and health. These findings also merit consideration when designing experiments for other MEA and repeated measurement systems where long-term planar culture could similarly impact organoid health and the interpretation of results.

## Acknowledgements

This research was supported by the Intramural Research Program of the National Institutes of Health (NIH). The contributions of the NIH author(s) were made as part of their official duties as NIH federal employees, are in compliance with agency policy requirements, and are considered Works of the United States Government. However, the findings and conclusions presented in this paper are those of the author(s) and do not necessarily reflect the views of the NIH or the U.S. Department of Health and Human Services.

## Disclosure Statement

Multi Channel Systems MCS GmbH (Harvard Bioscience), manufacturer of the MEA2100 acquisition system, provided the Mesh MEAs used in this study. The authors S.S. and J.A.C. are employees of Multi Channel Systems MCS GmbH. However, neither Multi Channel Systems MCS GmbH nor its employees influenced the collection, analysis, or interpretation of the data. The scientific conclusions presented in this manuscript are solely those of the authors affiliated with NIH/NIAID. The authors declare that the research was conducted without any commercial or financial relationships that could be interpreted as a potential conflict of interest.

## Author Contribution

C.L.H, S.T.F, and B.G conceptualized and designed the study. S.T.F conducted electrophysiology, immunoassays, light microscopy imaging, and cell viability assays. G.C and B.S performed, analyzed, and interpreted LCMS metabolomics. C.T and V.N designed and performed SEM imaging. H.E.S and S.T.F developed and optimized 3D organoid immunolabeling and clearing. K.W generated organoids. S.S and J.A.C provided the mesh MEA chips and the methodology for plating organoids. C.L.H, S.T.F, G.C, B.S, C.T, and J.A.C drafted the manuscript. All authors read and revised the final version.

